# Systematic dependency mapping identifies novel gene dependencies and clinically tractable targets in small cell lung cancer

**DOI:** 10.64898/2026.12.11.773388

**Authors:** Aadya Goel, Arnaud Augert

**Affiliations:** Department of Pathology, Yale University, School of Medicine, New Haven, CT, USA; Yale Cancer Center, New Haven, CT, USA

## Abstract

Small cell lung cancer (SCLC) is a devastating neuroendocrine tumor of the lung that accounts for approximately 15% of all lung malignancies. Due to its highly proliferative nature, early and widespread metastatic potential and recalcitrant features, the 5-year overall survival for patients diagnosed with extensive stage SCLC (ES-SCLC) remains below 10%. The addition of immunotherapies to mainstay frontline platinum-based chemotherapy has improved overall survival, with 10-15% of patients exhibiting durable long-term benefits. Recently, DLL3-directed bispecific T cell engagers have extended survival in the maintenance and relapsed setting. Despite these important clinical advances, effective therapeutic treatments still lack for the majority of patients diagnosed with SCLC. Unlike lung adenocarcinoma (LUAD) which harbors actionable oncogenic mutations such as *EGFR* and *KRAS*, SCLC is a tumor type that is driven by biallelic loss of the tumor suppressor genes *RB1* and *TP53*, mutations in genes that encode for epigenetic regulators (ERs), NOTCH receptors, cell cycle regulators and amplification and/or overexpression of both oncogenic and lineage specific transcription factors (TFs), none of which are currently targetable with clinical grade inhibitors. While functional genomic and drug screens have yielded novel therapeutic targets, genome-wide efforts have profiled a modest number of SCLC models. Thus, to date, no comprehensive cataloging of gene dependencies for pan-SCLC, genotype and/or transcriptional subtypes has been performed. Here, by mining two of the largest CRISPR-Cas9 screen and analytical datasets spanning thousands of cancer cell lines (Broad and Sanger institutes), we identify known and uncover novel lineage specific, genetic and transcriptional subset gene dependencies and therapeutic targets. The SCLC dependencies can be categorized into several modules: the SCF-SKP2 and neddylation axis, E2F-driven DNA replication, de novo purine and folate metabolism, the mevalonate pathway, and a pronounced and graded requirement for mitochondrial translation and oxidative phosphorylation. Conversely, SCLC is uncoupled from receptor tyrosine kinase, PI3K-AKT-mTOR and adhesion signaling to a degree not seen in other lineages. To identify SCLC-specific vulnerabilities, we further compared SCLC with neuroblastoma and with other neuroendocrine carcinomas. These analyses revealed core set of dependencies shared across neuroendocrine tumors regardless of the cell of origin, for example *ASCL1*, *FDPS* and *SDHC*, and dependencies restricted to SCLC, among them *SKP2*, *E2F3*, *MAT2A* and *IPPK*. Analysis at the level of individual models shows that the mitochondrial requirement is present across all transcriptional subtypes but more pronounced in *POU2F3*+ SCLC cell lines and that *MYC*-family (*MYC*, *MYCL*, *MYCN*) amplification defines a selective requirement for HOPS-complex endolysosomal trafficking. Finally, a covariate-shift transfer-learning framework for synthetic lethal interactions (SLIs) prediction independently recovered *CCNE2*, *SKP2* and *E2F3* as partners of *RB1* loss, converging on the same displaced cell-cycle requirement, and nominated *DNAJC19* as synthetic lethal with low expression of its paralog *DNAJC15*. Collectively these analyses provide a cross-validated catalog of pan-SCLC, neuroendocrine-shared, subtype and genotype selective dependencies and nominate several targets with existing clinical grade inhibitors. Functional validation in cell based and preclinical models coupled with mechanistic studies will determine the viable nature of such targets, reveal novel biology and pave the way for novel therapeutic strategies.

## Introduction

Small cell lung cancer (SCLC) is the most lethal form of lung cancer, and it is responsible each year for more than 200,000 deaths worldwide ^1^. The addition of immunotherapy (PD-L1 blockade) to front line chemotherapy has led to modest improvements in overall survival with a subset of patients showing durable long-term responses ^2^. Recent clinical advances including T cell engagers (TCEs) such as tarlatamab, a bispecific (*DLL3*/CD3) T-cell engager, or antibody drug conjugates (ADCs) are showing encouraging signs and expand the currently limited therapeutic options for patients ^3^ ^4–7^. Nonetheless, beyond front line and maintenance settings, for the majority of patients who do not respond to treatments, identifying novel drug targets and therapeutic strategies remains of utmost necessity.

Unlike other aggressive and recalcitrant cancers driven by actionable oncogenic mutations such as pancreatic ductal adenocarcinoma (PDAC) or lung adenocarcinoma (LUAD), SCLC is a tumor type that is mostly driven by loss of tumor suppressor genes (TSGs) and amplification and/or overexpression of oncogenic TFs for which no validated clinical grade inhibitors exist to date. Genomic analyses of human SCLC tumors have revealed that, in most cases, SCLC harbors biallelic loss of *RB1* and *TP53* as well as loss of function mutations in genes that encode for histone modifying enzymes (e.g., *KMT2D*, *KMT2C*, *CREBBP* and *EP300*) and remodelers (SWI/SNF complexes PBAF and cBAF) ^8–12^. Activating mutations or genomic alterations are also found including focal amplification and/or overexpression of *MYC* family members (*MYCL*, *MYC* and *MYCN*), amplification of *SOX2* and of cell cycle regulators (e.g., *CCNE1*) and loss of the tumor suppressor genes *PTEN* and NOTCH receptors ^8–12^. SCLC can be divided into major transcriptional subtypes driven by the expression of lineage specific transcription factors such as ASCL1 (SCLC-A), NEUROD1 (SCLC-N), POU2F3 (SCLC-P), ATOH1 or the lack thereof (often termed as triple negative, *YAP1* high (SCLC-Y) or inflamed (SCLC-I)) ^1,13–15^. These subtypes have unique biology and vulnerabilities that have been identified using functional genomic and drug screening approaches ^16,17^. For example, *BCL2*, *PAX9* and *KDM1A*/LSD1 inhibition preferentially target the ASCL1+ (A) subtype whereas *BRD9*, *PARP1*, *POU2AF2* and *IGF1R* targeting promotes more selective tumor killing in the POU2F3 subtype, and *AURKA/B* genetic and pharmacological inhibition more selectively target *MYC* high/NEUROD1 positive SCLCs ^18–23^. This subtype classification is continuously evolving, and whether these preclinical findings will translate into meaningful benefits for patients remains to be evaluated in clinical trials.

While several functional genomic efforts have revealed novel subtype specific vulnerabilities in human SCLC cell lines and pan-SCLC vulnerabilities in mouse SCLC cell lines ^21,24^, these laboratory based studies have only profiled a subset of SCLC cell lines. In recent years, the Cancer Dependency Map (DepMap) at the Broad and the Sanger institutes have screened thousands of cancer cell lines including SCLC cell lines ^25,26^. Recent updates now incorporate a more comprehensive list of models, recapitulating the major molecular subtypes of SCLC. In the present study, we take advantage of these rich functional genomic databases, which include matched genetic and transcriptional information, to build a comprehensive catalog of novel gene SCLC dependencies, therapeutic targets, SLIs, genetic and transcriptional subtypes, revealing novel biology, therapeutic targets and putative therapeutic strategies.

## Results

### An analytical framework for defining SCLC dependencies

To uncover novel genetic dependencies in SCLC, we examined genome wide CRISPR-Cas9 screening data from the Broad Institute DepMap 26Q1 release (25 SCLC models against 1,183 control cell lines) and from the Sanger Institute Project Score integrated dataset (15 SCLC models against 912 control lines) (**Fig. 1A**). Notably, all SCLC models in the Project Score dataset derive from Broad Avana screens that have been reanalyzed using the Sanger scoring and quality-control framework ^25^. The two analyses differ in the algorithm used to quantify fitness effects, apply unique filtering methods, and are comprise of distinct cell line panel size and lineage composition with 350 of 912 models originating from the Sanger library screens (Yusa library). In our analyses, we required concordance between both datasets to determine whether a dependency reflects true biology or whether it is an artifact of a comparator and/or an analytical pipeline. Two models (NCI-H841 and SW1271) initially annotated as SCLC were recently reclassified ^27^ and updated as *SMARCA4*-deficient undifferentiated tumors. In addition, NCI-H1339 has been recognized as partially contaminated. All three cell lines were thus excluded from the analyses.

**Figure 1.**
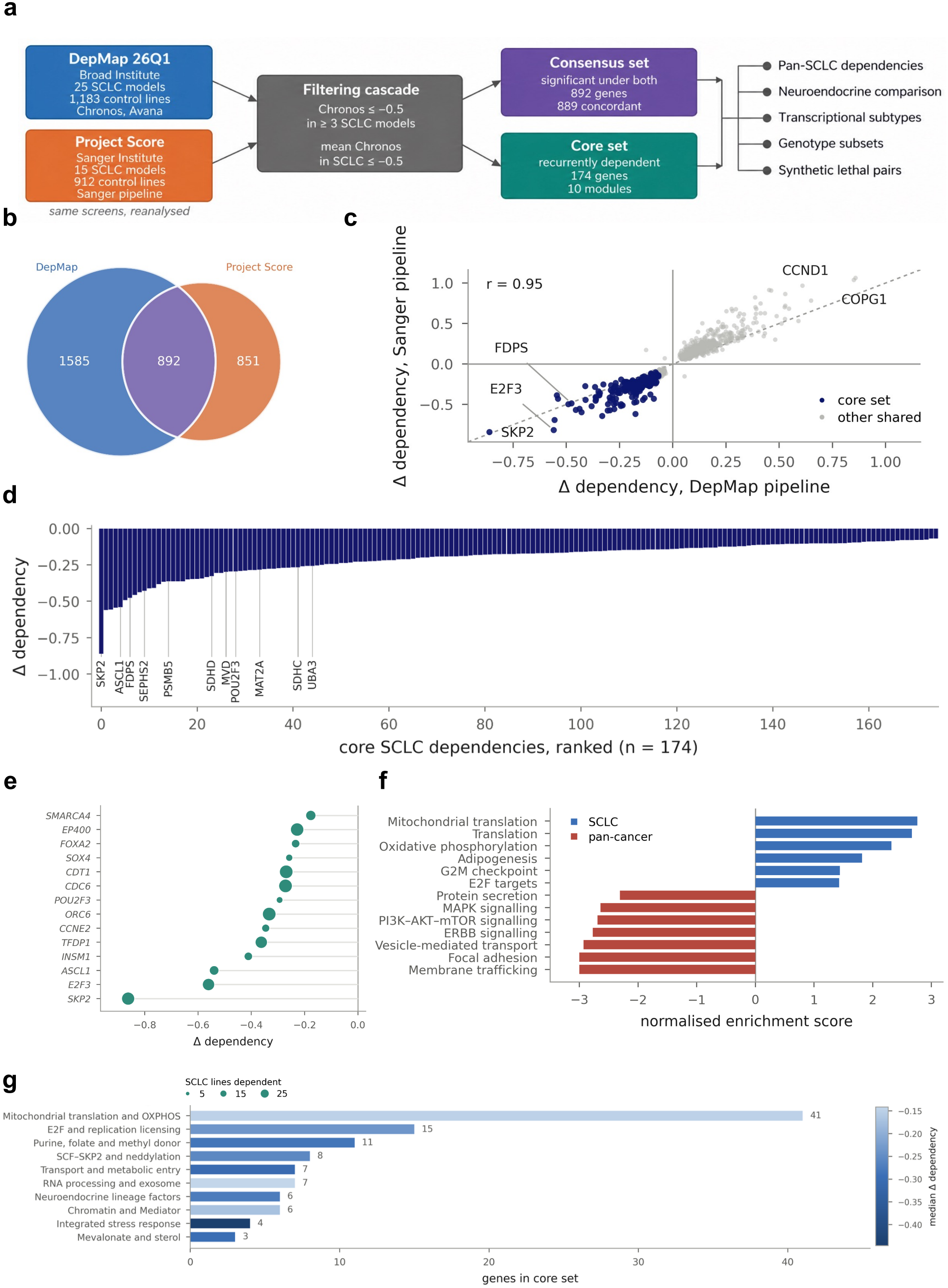
A cross-validated map of SCLC dependencies. **(A)** Analytical framework. Genome-wide CRISPR-Cas9 screening data from the DepMap 26Q1 release (25 SCLC models against 1,183 control lines) and from the Project Score integrated dataset (15 SCLC models against 912 control lines) was passed through a common filtering cascade requiring a Chronos or fitness score of -0.5 or below in at least three SCLC models and a mean score in SCLC of -0.5 or below. Genes significant and concordant under both analyses defined the consensus set; genes additionally recurrently dependent in both defined the core set. **(B)** Genes passing the filtering criteria under each analysis. **(C)** Differential dependency under the DepMap analysis against the Project Score analysis for the 892 shared genes, colored by group. Selected genes are labelled. r = 0.95, with 889 of 892 concordant in direction. **(D)** The 174 core dependencies ranked by differential dependency, with selected genes labelled. **(E)** Recovery of known SCLC and neuroendocrine dependencies. Point size indicates the number of SCLC models dependent at the -0.5 threshold. **(F)** Gene set enrichment analysis of the consensus ranking. Positive normalized enrichment scores indicate sets more required in SCLC, negative scores indicate sets more required in control lineages. **(G)** Modular composition of the core dependency set. Bar color encodes the mean differential dependency of each module.

Gene effects were quantified using Chronos scores in the DepMap analysis ^28^ and fitness scores in the Project Score analysis ^25^. We defined a gene dependency if the Chronos score for a given gene is less than or equal to -0.5 in a given cell line. Gene dependencies were considered recurrent, and therefore further analyzed, if they were identified in a minimum of 3 SCLC cell lines. Because a negative differential can arise either from a genuine genetic requirement in SCLC or from loss of a fitness advantage that gene disruption confers in other lineages, we additionally required that SCLC models be dependent for a specific gene in absolute terms (Chronos score less than or equal to -0.5). A concrete set of examples that appear to be dependencies in SCLC, but reflect a loss of fitness advantage, are the known SCLC tumor suppressor genes *TP53*, *RB1* and *CDKN1A*, together with a reciprocal gene set comprising *MDM2*, *MDM4*, *CCND1*, *CDK4*, *CDK6* and *RBL2* scoring in the opposite direction (**Fig. S1A**). Of the genes passing our criteria (p < 0.05, two-sided Welch’s t-tests), 1,585 were specific to the DepMap analysis, 851 to the Project Score analysis and 892 were shared, with 889 of 892 concordant in the direction of effect (**Fig. 1B-C**). Requiring recurrent dependency in both analyses in addition to concordant significance defined a core set of 174 genes (**Fig. 1D**).

### A core set of dependencies organized into modules

The core set recovered (n = 174 genes) revealed known vulnerabilities in neuroendocrine tumors, including the lineage transcription factors *ASCL1* and *POU2F3*, the neuroendocrine regulators *INSM1*, *FOXA2* and *SOX4*, and cell cycle and chromatin dependencies *SKP2*, *CCNE2*, *E2F3*, *TFDP1*, *CDC6*, *CDT1*, *ORC6*, *EP400*, *SMARCA4* (**Fig. 1E**). Gene set enrichment analysis ^29^ on the consensus ranking identified oxidative phosphorylation as the most strongly SCLC-enriched Hallmark set (NES = 2.32) and mitochondrial translation as the most significant Reactome set (NES = 2.76), ahead of E2F targets and G2M checkpoint (**Fig. 1F**). Out of the 174 genes, 108 genes fall into ten modules (**Fig. 1G**). The strongest single dependency in either analysis was *SKP2* (DepMap delta -0.86, dependent in 23 of 25 models). The machinery licensing cullin-RING ligase activity also scored including *UBA3*, the catalytic subunit of the NEDD8-activating E1 (in every SCLC model) together with *UBE2Q1*, *ELOC*, *RNF146* and the APC/C subunit *ANAPC2*. Neddylation is pharmacologically tractable through the clinical-stage NAE inhibitor pevonedistat ^30^ and has previously been identified as a vulnerability in SCLC ^24^. A DNA replication licensing module comprising *E2F3*, *TFDP1*, *CCNE2*, *ORC1*, *ORC6*, *CDC6*, *CDT1*, *CIT* and *CEP55* was recurrently required with *CCNE2* among the most selective genes in the entire dataset, scoring as a dependency in only 27 of all of the 1,208 screened models. Nucleotide metabolism genes also scored including *ADSL*, *PAICS*, *ATIC*, *GMPS*, *DTYMK* and *DUT*, together with the folate enzymes *DHFR* and *FPGS*. *MAT2A*, the methionine adenosyltransferase that is the established synthetic lethal partner of *MTAP* loss and itself a clinical stage target ^31^, was dependent in all 25 models. A mevalonate and sterol module included *FDPS* (dependent in 24 of 25 models) and *MVD*. This module has been implicated in mediating chemoresistance in SCLC ^32^, and mevalonate pathway dependency is established in mesenchymal neuroblastoma ^33^.

### SCLC selective dependencies relative to non-small cell lung cancer

Lung cancer is divided into two major groups, non-small cell lung cancer (NSCLC) and SCLC. To determine which of the dependencies above are SCLC selective, we compared Chronos scores of SCLC models with those of lung adenocarcinoma (LUAD) using the criteria listed above. This approach revealed SCLC selective vulnerabilities not identified in other lung cancer cell lines, including the lineage transcription factors *ASCL1*, *POU2F3* and *NEUROD1* and the neuroendocrine genes *INSM1* and *FOXA1/2*. One-carbon metabolism and purine/pyrimidine synthesis enzymes including *DHFR*, *PAICS*, *MTHFD1*, *GART* and *ATIC* as well as cell cycle regulators *SKP2*, *CCNE2*, *CDK2* and *CDK7*, and epigenetic regulators including *EP400,* the SWI/SNF subunits *SMARCA4*, *BRD9*, *ARID1A/B* and *SMARCD1*, the polycomb repressive complex 2 (PRC2) components *EED* and *SUZ12*, the SAGA/ATAC components *KAT2A* and *TADA3,* and the transcription factor *NFIB* (**Fig. S1B and data not shown**). All four succinate dehydrogenase subunits (SDHA-D) scored as preferentially required for SCLC growth relative to LUAD (**Fig. S1B and data not shown**). Comparing SCLC against each major NSCLC histology separately, revealed the number of SCLC selective hits (**Fig. S1D**).

### The mitochondrial requirement is prevalent in SCLC

Mitochondrial function was the single largest contributor to the core set. All four succinate dehydrogenase subunits scored, with *SDHC* dependent in all 25 models and *SDHD* in 24, alongside complex III (*UQCRC1*), complex IV and its assembly factors (*COX5B*, *COX6A1*, *COX7B*, *COX7C*, *COX10*, *COX14*, *COA3*, *COA5*, *COA7*), cytochrome c, and an extensive mitochondrial ribosome apparatus (*MRPL2*, *MRPL13*, *MRPL32*, *MRPL33*, *MRPL34*, *MRPL41*, *MRPL50*, *MRPL54*, *MRPS2*, *MRPS10*, *MRPS16*, *MRPS18A*, *MRPS22*, *MRPS24*, *DAP3*, *ERAL1*, *MALSU1*, *MRM3*) together with mitochondrial import and chaperone components (*GRPEL1*, *HSPA9*, *CHCHD4*, *ISCU*) (**Fig. S2B**).

Computed across every annotated subunit of each complex rather than only those entering the core set, the requirement is clearly graded along the electron transport chain (**Fig. S2A**). Complex II is both the strongest and the most selective, at a mean Chronos of -0.72 in SCLC and a difference of -0.18 against non-neuroendocrine models. Complex IV contributes the largest number of core set genes (nine in total) but its average subunit is the weakest of the five complexes with a Chronos score of -0.39 and a difference of -0.07. The core set members are a selected minority of its 34 subunits. Complex V and complex I follow at differences of-0.06 and -0.03, and complex III shows no SCLC enrichment at all. Examined per SCLC model, the requirement is present in every SCLC line but strongest in the *POU2F3* models (**Fig. S2C**). The requirement for succinate dehydrogenase is unexpected, because SDH loss-of-function mutations predispose to neuroendocrine tumors such as paraganglioma and pheochromocytoma and the complex is conventionally regarded as tumor suppressive in that setting ^34^. SDH activity has, however, been linked to de novo purine synthesis ^35^, a pathway that is itself required for SCLC growth and that scores in our core set.

### SCLC is uncoupled from receptor tyrosine kinase and adhesion signaling

The most significantly depleted Hallmark set in SCLC cell lines was PI3K-AKT-mTOR signaling (NES =-2.69), accompanied by protein secretion and apical junction. Analyses of the Reactome and KEGG datasets also revealed membrane trafficking and vesicle-mediated transport, focal adhesion, ERBB, MAPK, neurotrophin and insulin signaling, and Rho GTPase effectors (**Fig. 1F**). SCLC is therefore uncoupled from several key surface receptor input and adhesion-dependent signaling to a degree not seen in other lineages, providing a functional genomic account of the repeated failure of PI3K and mTOR pathway inhibitors in this disease.

### Pan-neuroendocrine and SCLC-restricted dependencies

Our analyses revealed that many SCLC dependencies are associated with neuroendocrine biology (**Fig.1**). To distinguish a dependency in SCLC from a dependency of neuroendocrine identity, we repeated the analysis with the 1,208 screened models and focused on SCLC (n = 25), neuroblastoma (n = 41), other neuroendocrine carcinoma (n = 4; three Merkel cell carcinoma and one pulmonary carcinoid) and non-neuroendocrine lineages (n = 1,133), and asked whether a gene dependency is enriched across neuroendocrine tumors, or whether it is more specifically required in SCLC compared to neuroblastoma (**Fig. 2A**). We focused on this particular analysis because there are two tumor types with neuroendocrine characteristics for which many models have been functionally screened (**Fig. S3A**). These analyses recovered lineage dependencies as positive controls. Five members of the neuroblastoma adrenergic core regulatory circuit, *ISL1* (delta +0.70, q = 0.006), *HAND2* (delta +0.55, q < 0.001), *GATA3* (delta +0.53, q = 0.006), *GATA2* (delta+0.31, q = 0.004) and *PHOX2B* (delta +0.32, q = 0.019), were significantly more required in neuroblastoma than in SCLC, alongside *MYCN* (delta +0.55, q = 0.11) and *ALK* (delta +0.25, q = 0.09), while *MYC* was more required in SCLC cell lines (-0.96, q = 0.016), consistent with the known biology and implication of MYC members between the two diseases (**Fig. 2C**). Besides known dependencies, 27 genes were enriched in neuroendocrine tumors as a class (q <= 0.10), and 102 were significantly more required in SCLC (**Fig. 2B,D**). From the core dependency set, 52 genes are shared with neuroblastoma, 27 are SCLC-restricted and 47 are required broadly across lineages (**Fig. 2D**). *SKP2* is both neuroendocrine-enriched and SCLC restricted (SCLC -1.59, neuroblastoma -0.74, q = 0.002), and *E2F3* is SCLC restricted without neuroendocrine enrichment (-0.95 versus -0.29, q = 0.0006), as are *TFDP1* (q = 0.049), *CDK2* (q = 0.006), *CDC6* (q = 0.066) and *CDT1* (q = 0.079), whereas *ORC6* is uniformly required in SCLC and neuroblastoma. The nucleotide module is largely SCLC-restricted, with *MAT2A* (q = 0.007), *DUT* (q = 0.004) and *ADSL* (q = 0.062) more required in SCLC, while *DHFR* and *DTYMK* are shared. As for the mevalonate module, *FDPS* and *MVD* are neuroendocrine dependencies shared with neuroblastoma (q < 0.001 and q = 0.003 against non-neuroendocrine lineages). Within succinate dehydrogenase, *SDHC* is shared while *SDHD* is SCLC restricted (q = 0.058) (**Fig. 2E, S3B**).

**Figure 2.**
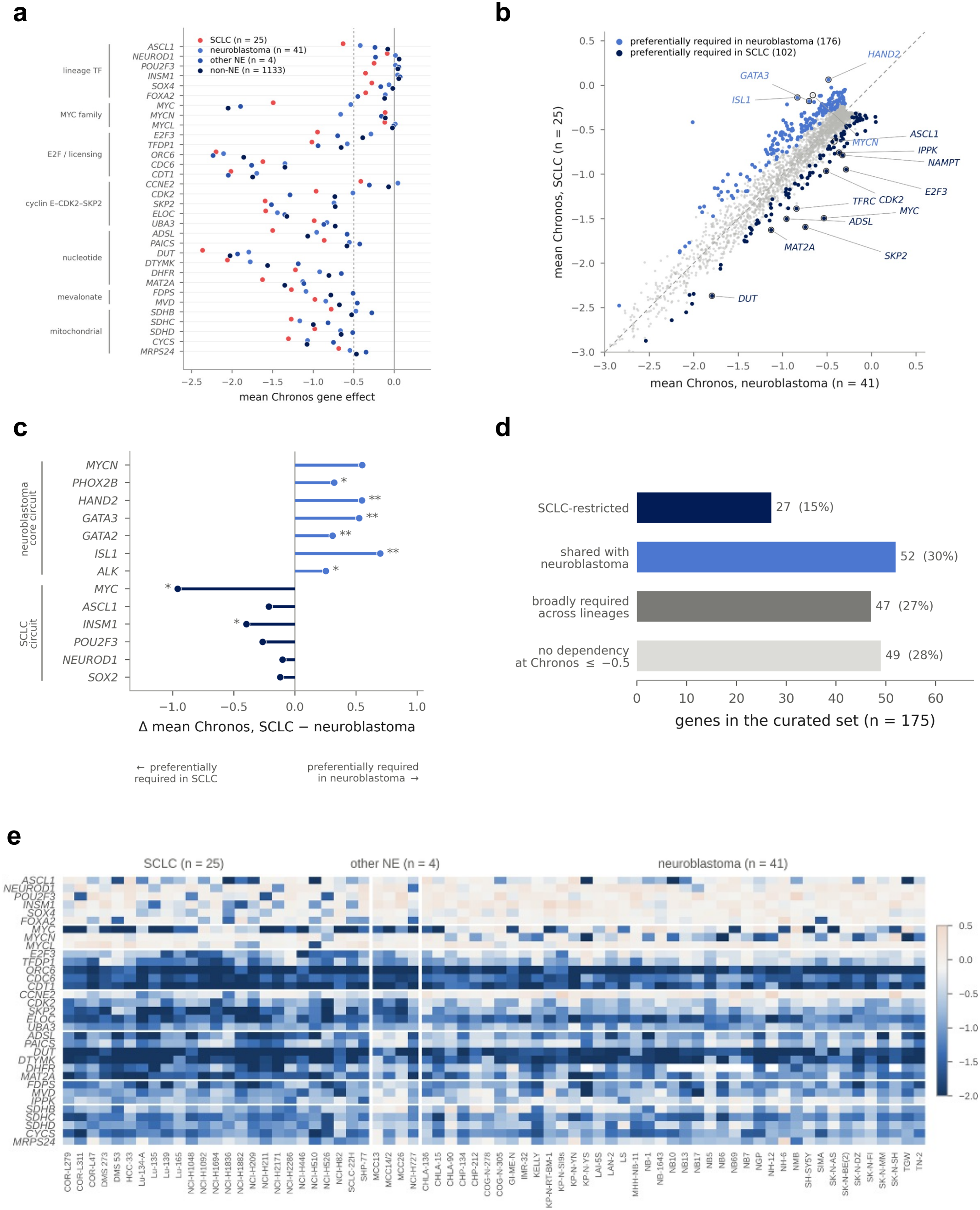
Nested neuroendocrine comparison separates lineage from disease. **(A)** Mean Chronos score for selected core dependencies in SCLC (n = 25), neuroblastoma (n = 41), other neuroendocrine carcinoma (n = 4) and non-neuroendocrine lineages (n = 1,133), grouped by module. The dashed line marks the -0.5 dependency threshold. **(B)** Mean Chronos score in SCLC against mean Chronos score in neuroblastoma, genome-wide, restricted to genes reaching -0.3 in either group. Points are colored by the direction of a significant difference at q <= 0.10. Selected genes are labelled. **(C)** Recovery of the two lineage circuits as positive controls, shown as the difference in mean Chronos score between SCLC and neuroblastoma. Asterisks denote q <= 0.10 and q <= 0.01. **(D)** Partition of the core dependency set into SCLC-restricted, shared with neuroblastoma, broadly required across lineages, and not reaching the dependency threshold in either neuroendocrine group. **(E)** Per-model Chronos scores across the 25 SCLC models, the four other neuroendocrine models and the 41 neuroblastoma models.

As for the lineage transcription factors, as expected, *ASCL1* is a dependency of neuroendocrine identity rather than of SCLC. It is strongly enriched against non-neuroendocrine lineages (-0.63 versus -0.08, q < 0.001) but indistinguishable between SCLC and neuroblastoma (-0.63 versus -0.42, q = 0.74). *INSM1* and *POU2F3* are neuroendocrine-enriched and additionally restricted to SCLC (*INSM1* -0.36 versus +0.04, q = 0.085; *POU2F3* -0.25 versus +0.02), although neither reaches on average the predefined -0.5 Chronos dependency threshold and they are thus selective effects rather than dependencies as we have defined them (**Fig. 2C**). *SMARCA4* and *SMARCB1* are shared across neuroendocrine tumors (q < 0.001 and q = 0.030) and are not SCLC-restricted (**Fig. S3B**).

### Transcriptional subtypes exhibit distinct dependency programs

Of the transcriptional groups represented among the SCLC models, three were of sufficient size for comparison under both analytical pipelines: *ASCL1* (n = 10), *NEUROD1* (n = 6) and *POU2F3* (n = 4), with three *ASCL1*/*NEUROD1* double-positive models and only one *ATOH1* and one *YAP1* model (**Fig. 3A**). Pairwise comparisons were performed under each analysis and intersected, yielding 161, 202 and 212 shared genes for the three comparisons with directional concordance of 100%, 99.5% and 99.5% (**Fig. 3B-D**). Most comparisons recovered its own lineage transcription factor, confirming that the framework detects the expected positive controls: *ASCL1* was *ASCL1*-selective in both comparisons in which it featured, and *POU2F3* was *POU2F3*-selective (**Fig. 3E**).

**Figure 3.**
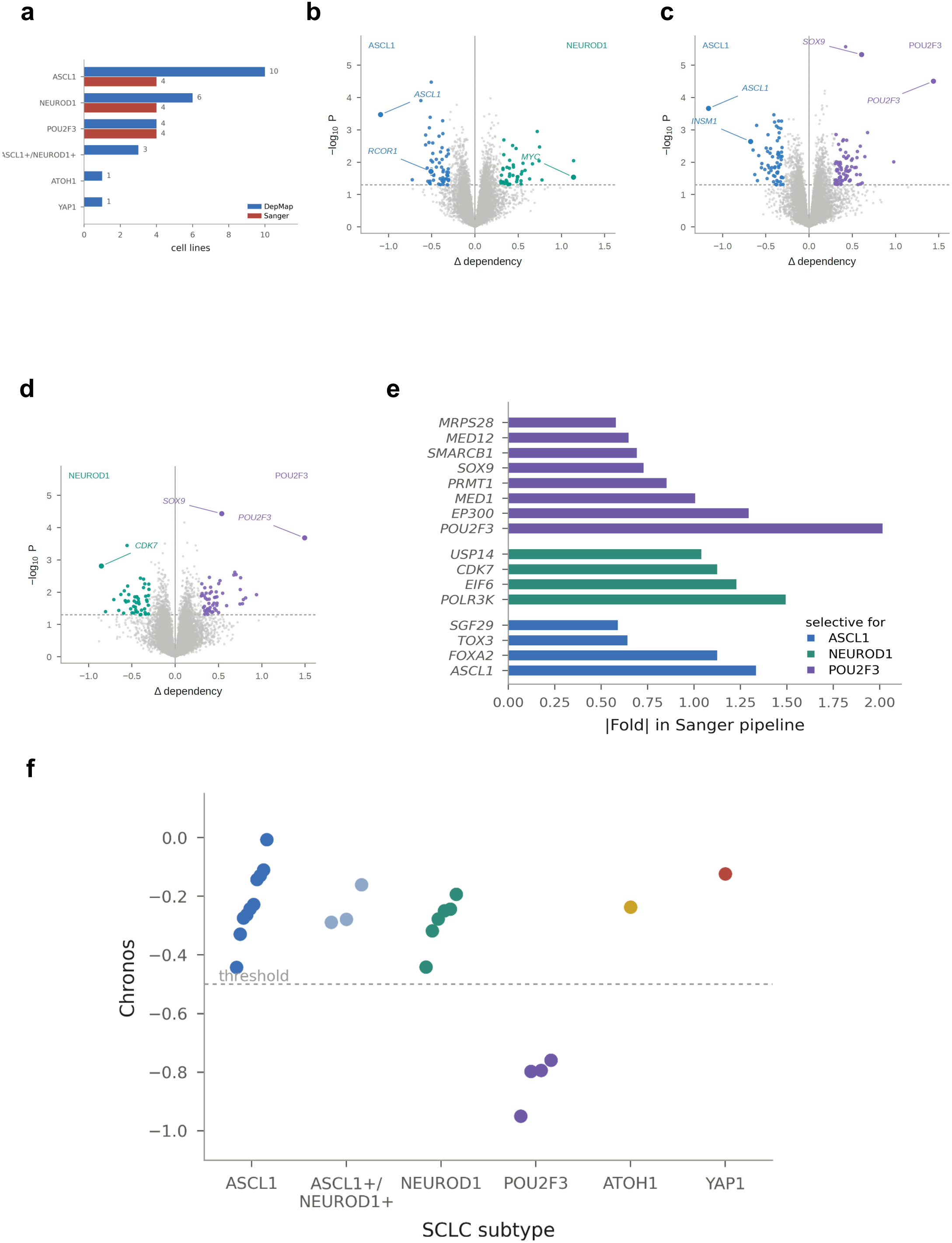
Transcriptional subtypes display distinct dependency programs. **(A)** Composition of the SCLC panel by transcriptional subtype. **(B-D)** Volcano plots depicting the pairwise subtype contrasts, **(B)** *ASCL1* versus *NEUROD1*, **(C)** *ASCL1* versus *POU2F3* and **(D)** *NEUROD1* versus *POU2F3*. Genes significant and concordant in direction under both analyses are highlighted. **(E)** Dependencies concordant under both analyses, grouped by the subtype for which they are selective. **(F)** *SOX9* Chronos score across all 25 SCLC models, colored by transcriptional subtype. The dashed line marks the -0.5 dependency threshold.

The *ASCL1* subtype was distinguished by a requirement for lineage and coactivator machinery, with *FOXA2*, the transcription factor *TOX3* and the SAGA component *SGF29* all concordant under both pipelines. The *NEUROD1* subtype was characterized by a program centered on transcription and translation capacity, with *CDK7*, the ribosome biogenesis factor *EIF6*, the deubiquitinase *USP14* and the RNA polymerase III subunit *POLR3K* (**Fig. 3E**). The *POU2F3* subtype yielded the clearest signal. *SOX9* was selectively required in *POU2F3* models relative to both *ASCL1* and *NEUROD1*, with the lowest concordant P values in any subtype contrast, and examined per model is dependent at the -0.5 threshold in all four *POU2F3* lines and in no other model in the panel (**Fig. 3F**). *SOX9* was previously identified as a dependency of *POU2F3*-expressing SCLC lines and experimentally validated ^36^. Together with the recovery of *POU2F3* itself and of the SWI/SNF subunits *SMARCA4* and *SMARCB1* ^20,21,37^, it highlights that our framework recovers some of the known biology for this subtype. Beyond these controls, the subtype was characterized by a requirement for the Mediator complex (*MED1*, *MED12*), the acetyltransferase *EP300*, the arginine methyltransferase *PRMT1* and mitochondrial ribosomal components including *MRPS28* (**Fig. 3E**).

### MYC-family amplification defines a dependency on endolysosomal trafficking

*MYC*, *MYCL* and *MYCN* amplifications are mutually exclusive and while they have unique functions and therapeutic strategies ^22,38,39^, some functional convergence in SCLC exists. We therefore analyzed them as a single genotype to increase statistical power and signal. Fifteen of 25 DepMap models carried an amplification of at least one family member. We displayed all 25 SCLC cell lines for amplification, expression and dependency (**Fig. 4A**), confirming that copy number and expression often track one another across the panel and that the dependency differences are more modest by comparison. Comparing amplified with non-amplified models under each analysis and intersecting yielded 78 shared genes, of which 77 were concordant (**Fig. 4C**). The strongest and most coherent signal was a requirement for the homotypic fusion and vacuole protein sorting (HOPS) tethering complex *VPS39* and *VPS41* which were both selectively required in amplified models under both analyses (**Fig. 4B**). This was accompanied by the mitotic checkpoint protein *BUB3*, *CDK2*, the kinetochore factor *ZNF207*, the ribosome biogenesis factor *RBM28*, the respiratory subunits *COX6A1* and *NDUFA4*, the sterol enzyme *LSS* and the purine enzyme *ADSS1* (**Fig. 4B/C**).

**Figure 4.**
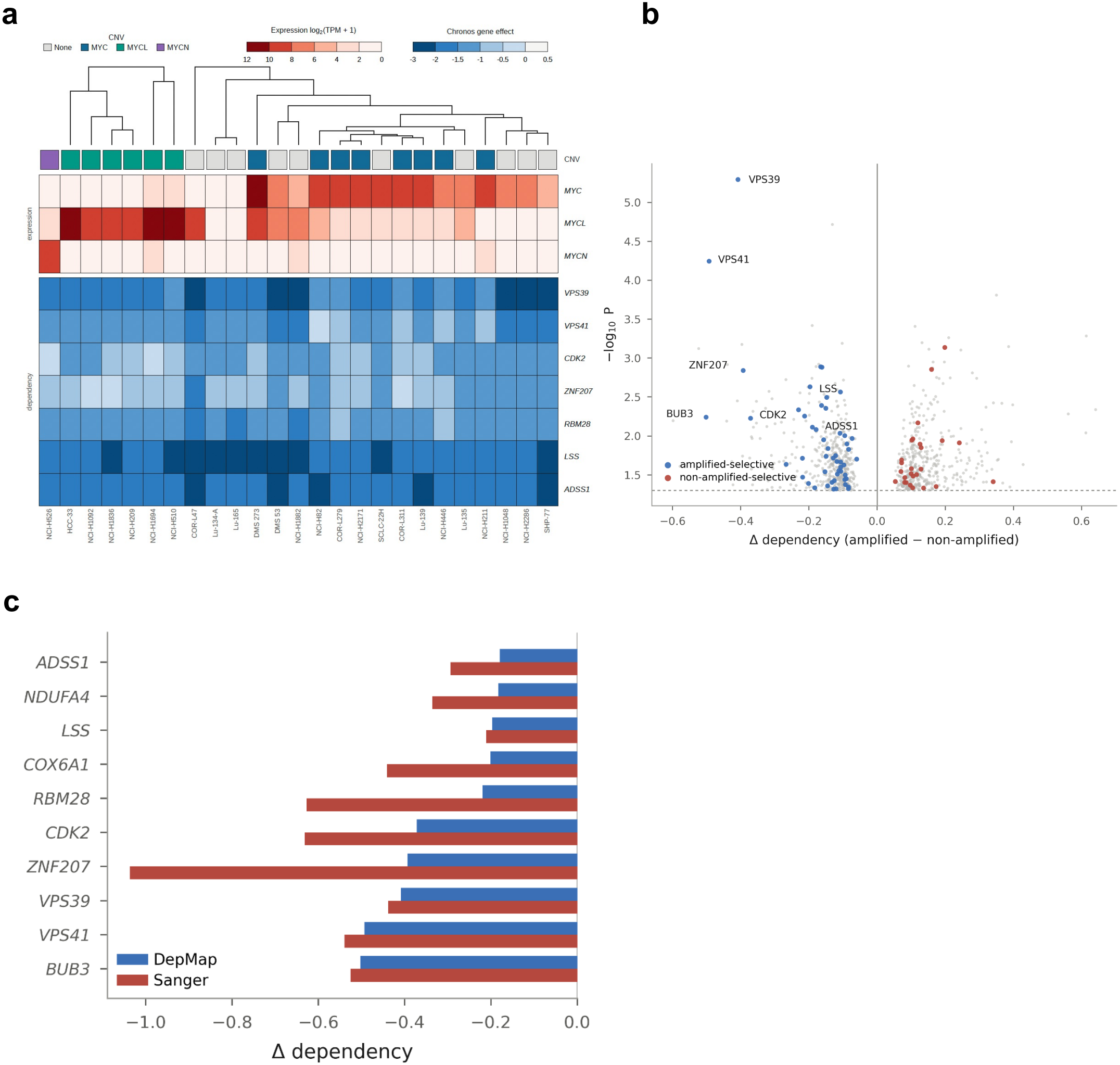
MYC-family amplification defines a requirement for endolysosomal trafficking. **(A)** *MYC*-family copy number, expression and dependency across the 25 SCLC models. The top block shows copy number for *MYC*, *MYCL* and *MYCN*, the middle block their expression (log2 TPM + 1), and the lower block Chronos scores for the genes differentially required between amplified and non-amplified models. **(B)** Amplified versus non-amplified models, plotted as differential dependency against uncorrected P value. Genes concordant under both analyses are highlighted by the direction of the effect. After Benjamini-Hochberg correction across the 893 genes tested, only *VPS39* reaches q <= 0.10. **(C)** Differential dependency under each analysis for the concordant hits.

### Synthetic lethal prediction recovers the displaced cell-cycle requirement

The analyses above identify genes required in SCLC relative to other lineages. Another important question is whether and which dependencies are conditional on the genetic lesions that define the disease. We applied a covariate-shift transfer-learning framework that reweights pan-cancer cell lines towards the SCLC distribution by kernel mean matching, learns feature importance through the average gradient outer product, and ranks expression and mutation features associated with each gene knockout, retaining the statistical power of the full panel while shifting feature learning towards SCLC.

Applied to *RB1*, a frequently observed genetic alteration in SCLC, the model recovered *CCNE2*, *SKP2* and *E2F3* as partners of *RB1* loss, each with independent literature support. These are the same three genes that our lineage analysis independently identifies as among the most selective dependencies in the disease. Indeed, *SKP2* is the single strongest dependency in the panel and is SCLC-restricted against neuroblastoma (q = 0.002), *E2F3* is SCLC-restricted (q = 0.0006), and *CCNE2* is a dependency in only 27 of 1,208 screened models.

The framework reproduces known expression-conditional dependencies with large effect. *ASCL1* knockout sensitivity tracks *ASCL1* expression across the SCLC panel (r =-0.78, 11 of 25 models dependent) and *MYC* knockout sensitivity tracks *MYC* expression (r =-0.75, 18 of 25 models dependent) (**Fig. 5A-B**). We applied an effect-size filter across the 88,092 expression-conditional pairs tested requiring that the predicted-sensitive group reach a median of -0.5 or below, that the reference group stay above -0.25, that the separation exceed 0.4, and that the knockout is not required in more than 30% of all screened models. This approach identified 86 pairs across 29 knockout genes (**Fig. 5C-D**). Seven of the 29 are mitochondrial (*NDUFA10*, *NDUFB11*, *NDUFS3*, *COA6*, *MRPS18C*, *YME1L1* and *DNAJC19*) and two are sterol and mevalonate enzymes (*PMVK* and *SQLE*), converging on the modules the lineage analysis identified independently. Newly identified predicated partners included the glutathione peroxidase 4 (GPX4) and a phosphoseryl-tRNA kinase (PSTK) (**Fig. 5D**).

**Figure 5.**
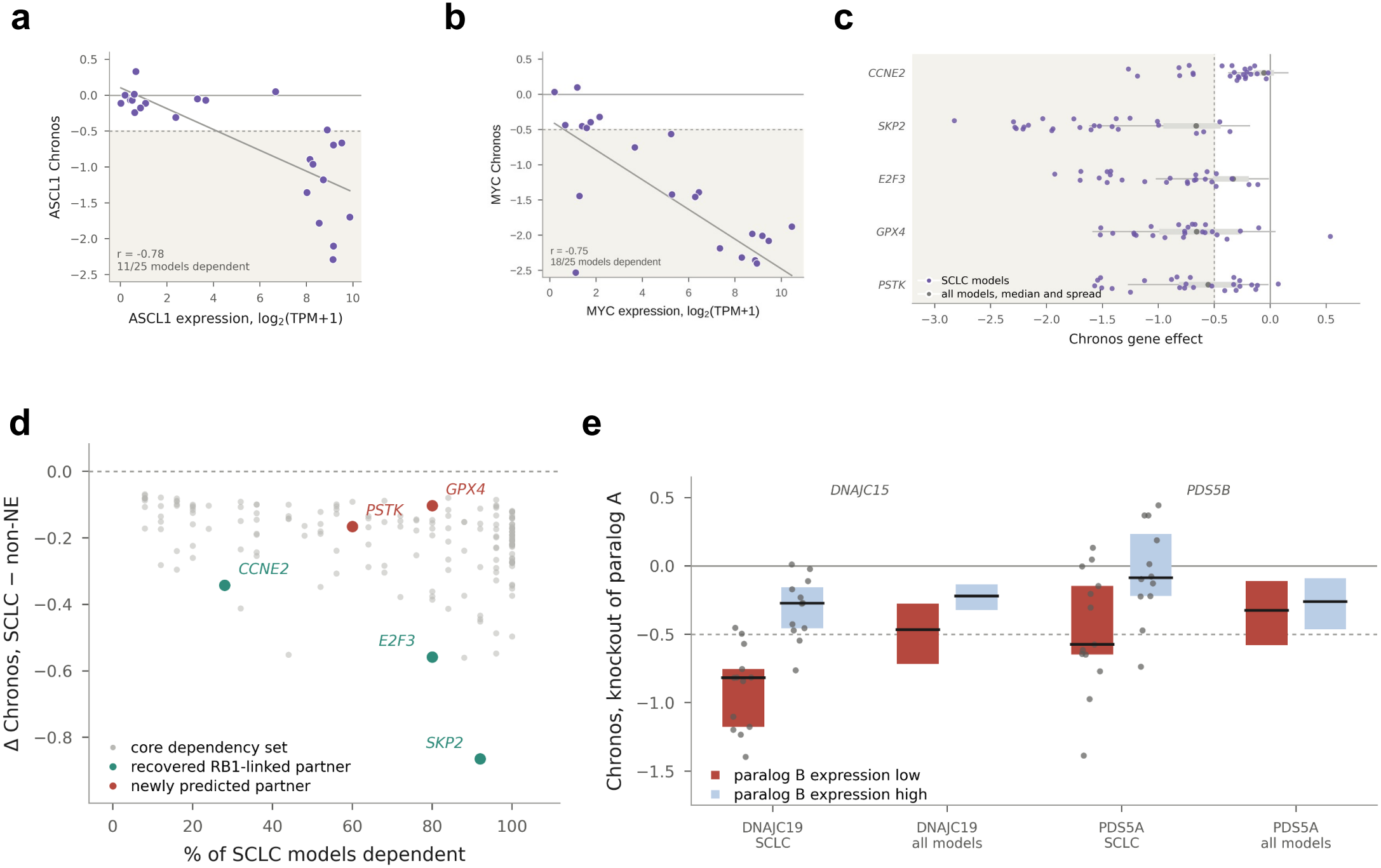
Synthetic lethal prediction recovers the displaced cell-cycle requirement. **(A)** *ASCL1* knockout Chronos score against *ASCL1* expression across the 25 SCLC models. **(B)** *MYC* knockout Chronos score against *MYC* expression. **(C)** Chronos score distribution across all 1,208 screened models for each predicted partner gene, with the 25 SCLC models overlaid. **(D)** SCLC selectivity against prevalence for the predicted partners, placed on the core dependency set. **(E)** Paralog synthetic lethality. Chronos score for knockout of *DNAJC19* and *PDS5A* in models with low and high expression of their respective paralogs *DNAJC15* and *PDS5B*, shown within SCLC and across all models with expression data.

Two interactions that survive this filter are paralog relationships, a class with established precedent in cancer dependency data ^40^. *DNAJC19*, the J-domain co-chaperone of the mitochondrial presequence translocase import motor, is required specifically in models with low expression of its paralog *DNAJC15*. Within SCLC, the *DNAJC15*-low group has a median Chronos of -0.82 against -0.27 in the *DNAJC15*-high group, with 11 of 13 low-expressing models dependent (r = 0.82, P = 8e-05). This relationship replicates across all 1,140 models with expression data (P < 1e-16) while being roughly twice as deep in SCLC (**Fig. 5E**). *DNAJC19* functions with *HSPA9* in the import motor, and *HSPA9*, *GRPEL1*, *CHCHD4* and *ISCU* are all members of the mitochondrial import module in the core set which is consistent with the rest of the dependency map. *PDS5A* shows the same pattern against its cohesin accessory paralog *PDS5B* (median -0.58 against -0.09, P = 0.014) with an effect that is largely confined to SCLC.

## Discussion

To date, small cell lung cancer has no targeted therapy. Our analysis of the dependency map argues that the genes required for SCLC growth are not driver mutations but rather metabolic, chromatin complexes and members of the cell cycle machinery. Interestingly, several of them are druggable with compounds that already exist. Perhaps, the most studied of these is the cell cycle, and it is now supported from two directions. Biallelic *RB1* loss removes the substrate on which cyclin D-CDK4/6 acts, and the dependency data show the consequence directly. *CDK4*, *CDK6* and *CCND1* are dispensable in SCLC, while cyclin E, *CDK2* and *SKP2* are among the strongest requirements in the panel. *SKP2* was the single strongest dependency in either analysis and remains SCLC-restricted when SCLC is compared with neuroblastoma rather than with a pan-cancer background. The synthetic lethal analysis also shows that this displaced requirement is conditional on *RB1* loss itself, recovering *CCNE2*, *SKP2* and *E2F3* as *RB1* partners. A displaced rather than an absent requirement explains both why *CDK4/6* inhibitors have no rational path in this disease and why *CDK2* and *SKP2* should be the cell cycle nodes of interest. The requirement extends upstream to neddylation. *UBA3*, the catalytic subunit of the NEDD8-activating enzyme (NAE), required to turn on the SCF ^SKP2^ E3 ubiquitin ligase complex, scored in every model, and makes NAE inhibition a mechanistically motivated way to reach it with a clinical-stage compound.

The metabolic node involves *FDPS* which was required in 24 of 25 models and is the direct target of nitrogen-containing bisphosphonates, a drug class with decades of clinical use, established safety and routine use in patients with bone metastatic disease. The nested comparison shows that this requirement is shared with neuroblastoma rather than specific to SCLC. *MAT2A*, dependent in all 25 models and SCLC-restricted against neuroblastoma, is a clinical-stage target, and the presence of *FPGS* alongside *DHFR* suggests an intrinsic sensitization to antifolates that could be tested with compounds already approved.

SCLC is uncoupled from receptor tyrosine kinase, PI3K-AKT-mTOR and adhesion signaling to a degree not seen in other lineages, and the genes whose loss is best tolerated are the trafficking, adaptor and adhesion components that transmit surface input. A series of trials of PI3K and mTOR pathway inhibitors in SCLC has failed, and this provides a functional genomic account as of why this might be the case.

Our findings also suggest that *ASCL1*, long treated as the defining SCLC dependency, is equally required in neuroblastoma and is better described as a dependency of neuroendocrine identity, while *E2F3* is restricted to SCLC and is the more specific target of the two. This comparison also recovered the adrenergic core regulatory circuit of neuroblastoma and the *MYCN* dominant state of neuroblastoma. We thus would argue that any dependency study in a lineage-defined tumor should report selectivity against the nearest available lineage in addition to a pan-cancer comparison. Finally, *MYC*, *MYCL* and *MYCN* amplifications merged as a single functionally convergent genotype revealed a requirement for the HOPS-complex endolysosomal trafficking.

## Limitations

The neuroendocrine comparison is constrained by the cell lines that have been screened rather than by the analysis. DepMap contains no neuroendocrine prostate carcinoma model, no gastroenteropancreatic neuroendocrine tumor line, no medullary thyroid line, and no virus-positive Merkel cell carcinoma lines. The only pulmonary carcinoid model is NCI-H727. The four epithelial neuroendocrine models available are therefore too few to support a thorough analysis, and all three Merkel lines among them are MCPyV-negative with a contested classification. The comparison we can make with adequate power is against neuroblastoma, which is a neural-crest tumor of childhood rather than an epithelial neuroendocrine carcinoma. Genes shared between SCLC and neuroblastoma are shared across a considerable developmental distance and are, if anything, more likely to reflect a general neuroendocrine program than genes shared between two closely related epithelial tumors would be. Thus, genes that separate the two cannot be assumed to separate SCLC from large cell neuroendocrine carcinoma of the lung, from neuroendocrine prostate cancer, or from high-grade gastroenteropancreatic neuroendocrine carcinoma, which are the comparators of greatest clinical relevance and are all absent. In addition, the dependencies nominated here are hypotheses generated from functional genomic data and require experimental validation. Expression filtering, single-cell analysis of patient samples and cell-surface proteomic data will be further incorporated to refine the current findings and help prioritize the lead candidates such as the *SKP2*-neddylation axis, *FDPS* and *MAT2A*, which are tractable with existing compounds and testable in vivo without the requirement for new chemistry.

## Methods

### Datasets

CRISPR-Cas9 gene effect scores were taken from the DepMap 26Q1 release (Chronos scores, Avana library) and from the Project Score integrated dataset (quantitative fitness scores). Model annotation, copy number and gene expression (log2 TPM + 1, protein-coding genes) were taken from the matching DepMap 26Q1 release. All datasets were aligned by DepMap model identifier. Gene symbols were stripped of their Entrez suffix and duplicated symbols were collapsed, retaining the first occurrence.

### Model selection and group assignment

Models were assigned to groups using the DepMap 26Q1 model annotation table. Small cell lung cancer was defined as OncotreeSubtype “Small Cell Lung Cancer” (n = 25), neuroblastoma as OncotreePrimaryDisease “Neuroblastoma” (n = 41), and other neuroendocrine carcinoma as OncotreeSubtype “Merkel Cell Carcinoma” or “Lung Carcinoid” (n = 4). Models annotated “*SMARCA4*-deficient undifferentiated tumor” (n = 2) or “Small Cell Carcinoma of the Ovary” (n = 3) were excluded from all groups, the latter are *SMARCA4*-deficient and not neuroendocrine despite the historical name. The remaining 1,133 models formed the non-neuroendocrine comparator. Three models previously assigned to the Project Score SCLC cohort were excluded: NCI-H841 and SW1271, now annotated as *SMARCA4*-deficient undifferentiated tumors, and NCI-H1339, which has been recognized as partially contaminated.

### Definition of a dependency and the core set

A gene was considered a dependency in a given model at a Chronos or fitness score of -0.5 or below, and recurrent in SCLC when this threshold was met in at least three SCLC models. Because a negative differential can arise from loss of a fitness advantage rather than from a requirement, SCLC models were additionally required to be dependent in absolute terms. Differential dependency was tested by two-sided Welch t test. Genes passing these criteria under both the DepMap and Project Score analyses, with concordant direction of effect and recurrent dependency in each, defined the core set.

### Permutation-based error estimate

Because the two analyses share screens, no false discovery rate was derived from their agreement. Lineage labels were instead shuffled across the 1,208 screened models, 25 models were assigned at random to a pseudo-SCLC group, and the complete selection procedure was repeated 500 times. The empirical false discovery rate was computed as the mean number of genes passing the criteria under permutation divided by the number observed, and the permutation P as the fraction of permutations yielding at least the observed count. The procedure was repeated across a grid of significance and effect-size thresholds.

### Pathway enrichment analyses

Pre-ranked gene set enrichment analysis was performed on the consensus ranking using the negative Welch t statistic, against the Hallmark, Reactome, KEGG and Gene Ontology biological process collections. Normalized enrichment scores and Benjamini-Hochberg adjusted P values are reported. Leading-edge genes were inspected for every set discussed in the text.

### Neuroendocrine contrasts

Two contrasts were computed for every gene with at least three non-missing values per group. Neuroendocrine versus non-neuroendocrine, and SCLC versus neuroblastoma, each by two-sided Mann-Whitney U test with Benjamini-Hochberg correction across all tested genes. A gene was called neuroendocrine-enriched when the neuroendocrine mean was at or below -0.5, the difference was negative and q was at or below 0.10, and SCLC-restricted when the SCLC mean was at or below -0.5, the difference against neuroblastoma was negative and q was at or below 0.10, with the SCLC-restricted call taking precedence. Robustness of the SCLC-restricted calls was assessed by recomputing each test with every single model removed in turn.

### Respiratory chain complex assignment

Complex membership was assigned by gene symbol, with NDUFA, NDUFB, NDUFS, NDUFV and NDUFC genes assigned to complex I, *SDHA-D* and the assembly factors *SDHAF1* and *SDHAF2* to complex II, the UQCR family and *CYC1* to complex III, the COX family together with *NDUFA4*, *COX10*, *COX14*, *COX15*, *COA3*, *COA5*, *COA6*, *COA7*, *SCO1*, *SCO2* and *SURF1* to complex IV, and the ATP5 family to complex V. *NDUFA4* was assigned to complex IV following its reassignment from complex I. Means were computed across every assigned subunit present in the screen, not only those entering the core set, so that the grading between complexes is not conditioned on the selection.

### Transcriptional subtype contrasts

Subtype assignment was taken from the curated SCLC subtype table. Pairwise contrasts were computed between subtypes under each analysis and intersected, retaining genes significant and concordant in direction under both. One-versus-all contrasts compared each subtype with all remaining SCLC models combined, with the hypothesis space restricted in advance to the 2,700 genes scoring at or below -0.5 in at least three SCLC models. These were computed by two-sided Welch t test with Benjamini-Hochberg correction within that set. The smallest attainable two-sided Mann-Whitney P for each group size was computed as 2 divided by the number of ways of choosing the smaller group from 25 models, and compared with the Benjamini-Hochberg threshold for the most significant of 2,700 tests.

### Genotype contrasts

*MYC*-family amplification status was taken from copy number calls and treated as a single genotype, a model being assigned to the amplified group if any of *MYC*, *MYCL* or *MYCN* was amplified. Co-amplified models are shown as their highest-copy member. Amplified and non-amplified models were compared under each analysis and the results intersected.

### Synthetic lethal interaction prediction

Chronos gene-effect scores, expression profiles and damaging or hotspot mutation calls were aligned by model identifier. Expression features were log-transformed and standardized, mutation features were encoded as binary indicators, and the concatenated embeddings were normalized to unit L2 norm. A multi-output kernel ridge model with a Laplace kernel was fitted across all knockouts, and feature importance was taken from the average gradient outer product. Kernel mean matching was used to reweight pan-cancer models towards the centroid of the SCLC embeddings, with weights constrained to 0.1-10 and mean 1 over 25 updates, and the transferred coefficients were regularized towards the unweighted pan-cancer solution. Expression candidates were scored from the SCLC feature-viability correlation with a boost from above-average transferred importance. Mutation candidates were scored from the pan-cancer correlation, retaining negative associations only. Candidate partners were required to reach log TPM of at least 1 in at least 25% of SCLC models, and thresholds were set per channel by the elbow of the sorted top-versus-background score curve. Candidate interactions were then filtered on effect size. The predicted-sensitive group was required to reach a median Chronos of -0.5 or below, the reference group to remain above -0.25, the difference in medians to exceed 0.4, and the knockout gene not to be required in more than 30% of all screened models. Groups were defined by median split on the partner feature and compared by Mann-Whitney U test.

## Supplementary figures

**Figure S1.**
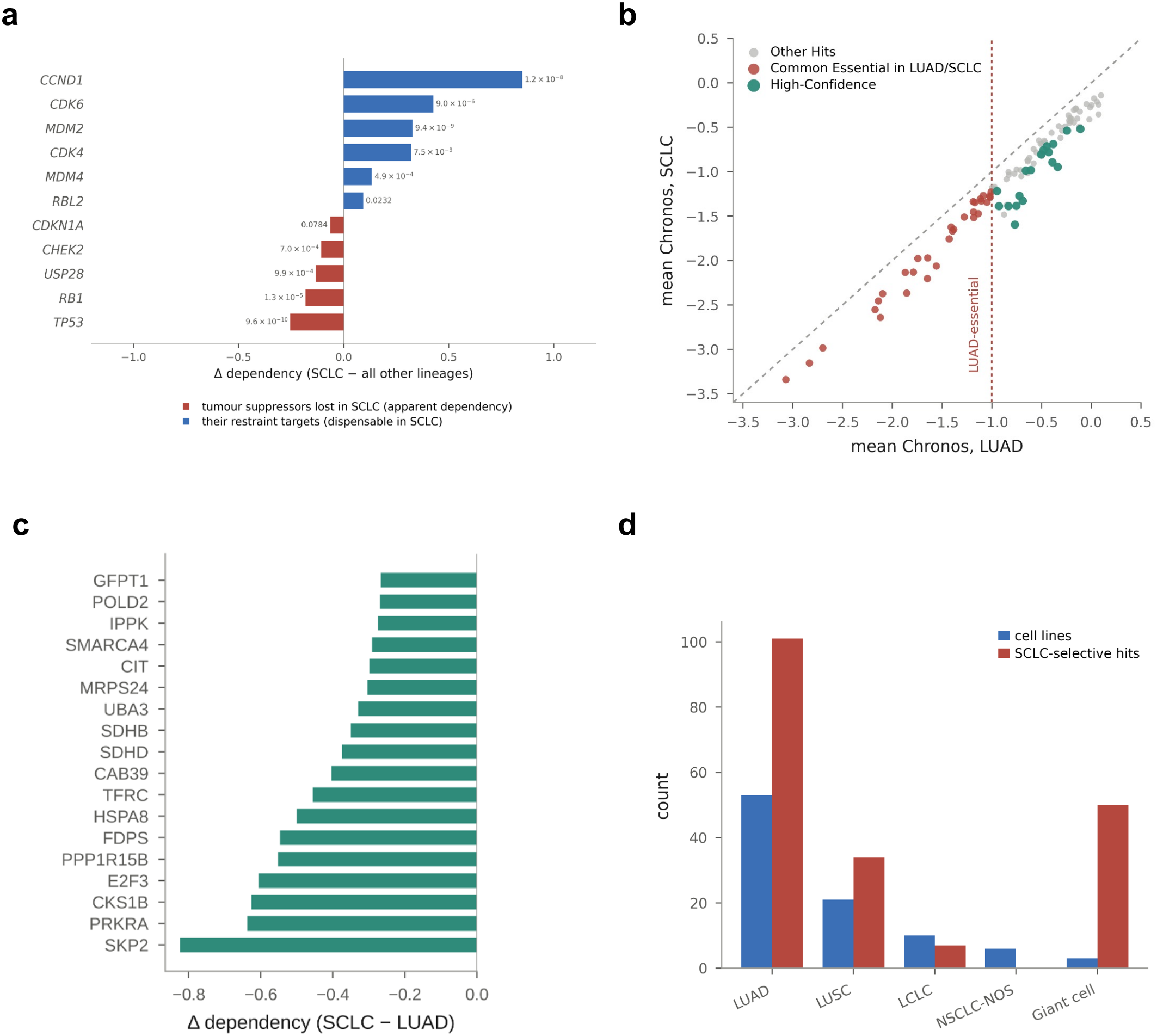
Loss of restraint produces apparent dependencies and SCLC-selective dependencies relative to LUAD. **(A)** Differential dependency between SCLC and all other lineages for the tumor suppressors recurrently lost in SCLC and for their reciprocal restraint targets, with uncorrected P values from two-sided Welch t tests. Disrupting a tumor suppressor is neutral in SCLC, where it is already lost, but confers a growth advantage in wild-type lineages, inverting the sign of the differential and producing an apparent dependency. The reciprocal set behaves as predicted. The cyclin D-CDK4/6 module is dispensable in SCLC precisely because its effector *RB1* is absent. These genes are excluded from the consensus list by the requirement that SCLC models be dependent in absolute terms. **(B)** Differential dependency between SCLC and LUAD models, with selected lineage, metabolic, cell cycle and chromatin dependencies highlighted in green. **(C)** Top SCLC dependencies compared against LUAD. **(D)** Number of cell lines for each lung cancer histology and the respective number of SCLC selective hits when comparing to this histology.

**Figure S2.**
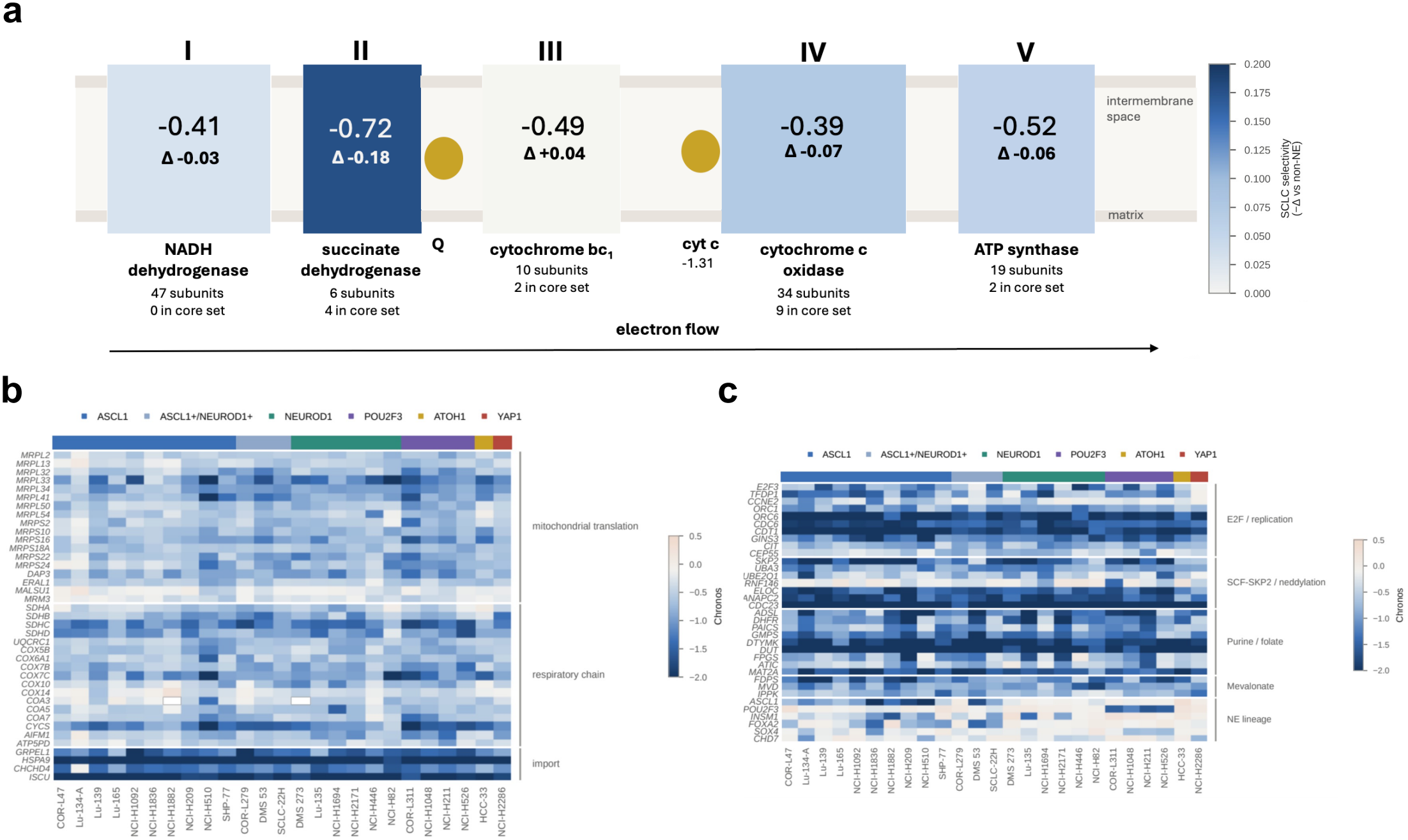
The mitochondrial requirement is graded across the respiratory chain. **(A)** Schematic of the electron transport chain. Each complex is shaded by its SCLC selectivity, defined as the difference between the mean Chronos score in SCLC and in non-neuroendocrine models, computed across every annotated subunit of the complex rather than only those entering the core set. The mean SCLC Chronos score, the difference, the total number of subunits and the number entering the core set are given for each complex. *NDUFA4* is assigned to complex IV following its reassignment from complex I. **(B)** Per-model Chronos scores for the mitochondrial translation, respiratory chain and import modules across the 25 SCLC models, annotated by transcriptional subtype. **(C)** Per-model Chronos scores for the remaining core modules, annotated by transcriptional subtype.

**Figure S3.**
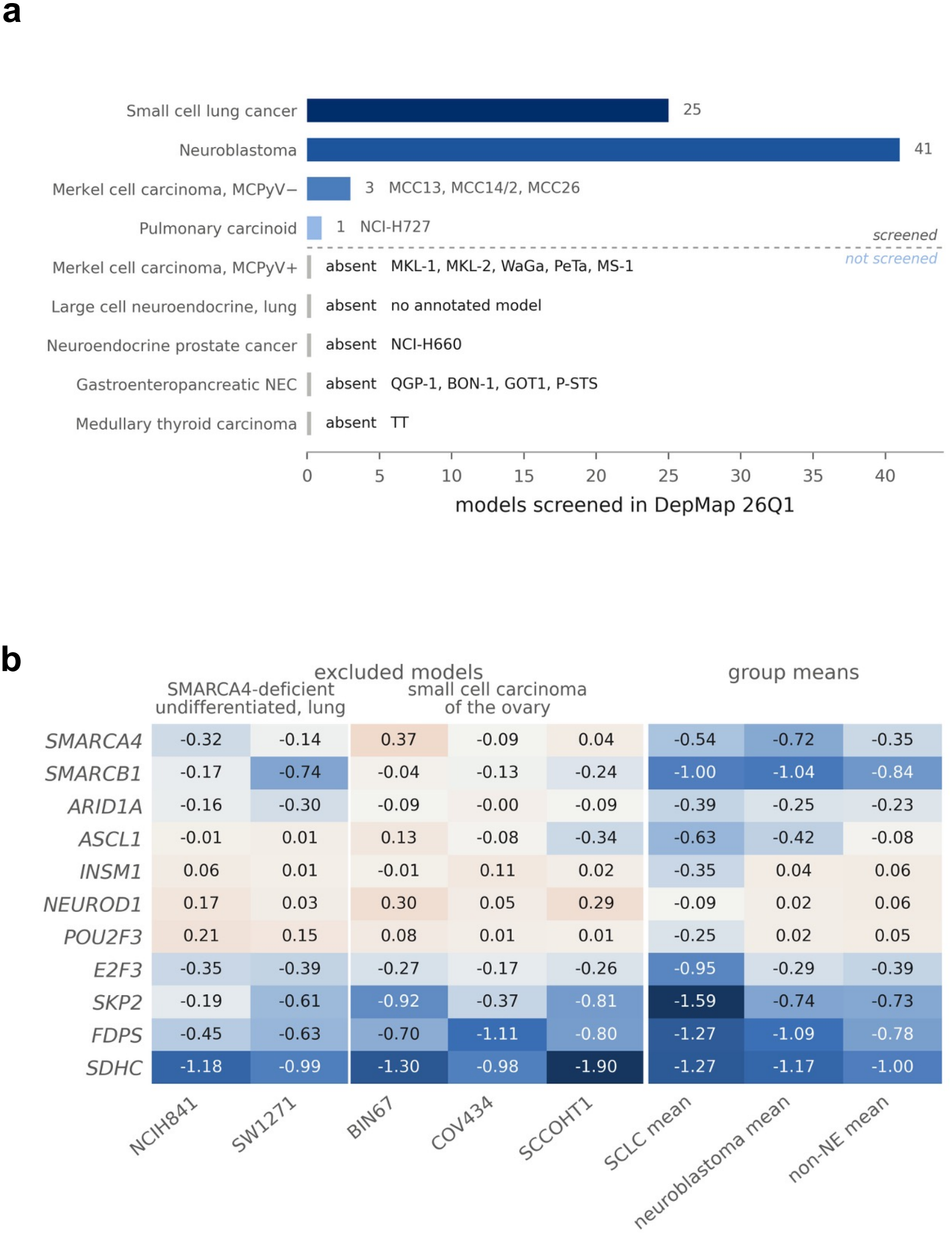
Composition of the neuroendocrine comparator. **(A)** Neuroendocrine entities screened in DepMap 26Q1. Entities with no screened model are named. No neuroendocrine prostate carcinoma, gastroenteropancreatic neuroendocrine, medullary thyroid or virus-positive Merkel cell line is present, and the only pulmonary carcinoid model is NCI-H727. **(B)** The five models excluded from every group, shown against the SCLC, neuroblastoma and non-neuroendocrine group means for lineage transcription factors and selected dependencies. The *SMARCA4*-deficient undifferentiated lung tumors and the small cell carcinoma of the ovary lines carry no neuroendocrine transcription factor dependency, supporting their exclusion.

## Notes

### Competing Interest Statement

The authors have declared no competing interest.

